# Cross-session Neural Data Augmentation using Demixed Principal Component Analysis for Population Decoding

**DOI:** 10.64898/2026.12.09.772559

**Authors:** Pierre N. Attya, Benjamin Goolsby, Bassem A. Abdullah, Seif Eldawlatly, Karim G. Oweiss

## Abstract

Neural population recordings provide unprecedented opportunities for understanding neural circuit correlates of behavior. However, the limited size of individual recording sessions and the distinct populations recorded across sessions make it difficult to accumulate sufficient training data for modeling neural-behavior relationships, particularly under non-stationarity of neural signals. Here, we present a data augmentation approach that exploits demixed principal component analysis (dPCA) to translate neural recordings across sessions and animal subjects into a common neuron space, thereby enabling data-efficient training of recurrent neural network (RNN) decoders. We validated this approach using two-photon calcium imaging data from Posterior Parietal Cortex (PPC) in head-fixed mice performing an auditory categorization task in which animals learn to report the frequency category of sequentially presented tones. We first demonstrate that linear separability along the stimulus and decision axes emerges in the latent dPCA space, separability that is absent at the single-neuron level. We then introduce a modified dPCA framework that uses single-trial transformation and inverse transformation to generate synthetic trials from non-reference sessions that are subsequently reconstructed to augment the neural space of a designated reference session. Training an LSTM-based RNN on this augmented dataset consistently improves validation and test-set decoding of both the stimulus and decision categories compared to training solely on real data. These results demonstrate that cross-session latent decomposition and reconstruction provide an effective framework for augmenting neural population data, reducing the reliance on real data while improving neural decoding performance.

## 1 Introduction

Decoding neural population activity provides a powerful means of linking ensemble dynamics to behavior [1-3]. Among the available recording modalities, calcium imaging has become increasingly popular because it enables simultaneous monitoring of large neuronal populations over extended periods from anatomically identified regions of interest (ROIs) within a given field of view (FOV) facilitating the study of neuronal representations within single trial epochs, and the associated changes during learning [2,4]. However, decoding calcium imaging data remains challenging because the recorded fluorescence signals are a proxy of suprathreshold neuronal activity. Slow indicator dynamics, variability in fluorescence amplitudes as a function of spike events, and substantial trial-to-trial variability all reduce the effectiveness of decoders trained directly on raw fluorescence traces [2,3]. These challenges motivate the development of representation-learning approaches that extract robust, task-relevant neural features capable of generalizing across experimental conditions and recording sessions [3,5,6].

Longitudinal calcium imaging experiments within a single animal typically image different FOVs across sessions [4,7]. Across animals, FOV co-registration to a common coordinate system that allows within and across region comparisons is difficult [6]. Even within the same FOV across session, tracked neurons experience representational drift despite fixed task parameters [4,8,9,10]. Together, these factors limit the ability to integrate findings across sessions, and the amount of data that can be used to train neural decoders, for example, in brain-computer interface (BCI) applications [9,11,12,13]. As a result, developing neural decoders that generalize across multi session recordings remains challenging and often requires frequent retraining using newly acquired data [4,6,8].

Several solutions have been proposed to address these challenges. Neuronal cell registration tracks the same ROIs to align activity by location within FOV, but it remains limited by imperfect matches and cannot be extended across different animals or widely separated recording sessions [4,6,7]. Dimensionality reduction techniques such as Principal Component Analysis (PCA) reduce noise and reveal latent space structure within a session but they do not explicitly disentangle task-related variability from other sources of variability in neural activity [1]. Demixed PCA (dPCA) addresses this limitation by decomposing activity into components tied to task variables (stimulus, time, condition), producing an interpretable task space useful for longitudinal analysis when neuron correspondence is imperfect [1,5]. Probabilistic decoding and feature extraction also outperform methods operating directly on raw fluorescence signals [3]. Moreover, studies show stable population dynamics can persist despite single-neuron representational drift [8], while cross-subject widefield imaging studies further demonstrate that atlas-aligned shared representations support transfer across subjects, motivating shared latent-space approaches [6,14,15]. Collectively, these findings suggest that population-level latent spaces provide a substrate for integrating neural recordings across sessions and subjects.

In this paper, we introduce a modified dPCA implementation for cross-session calcium-imaging decoding [1,3,5,6]. The proposed method uses the dPCA task-variable space identified in a reference session to synthesize new population data across other sessions that could differ in population size, FOV coordinates and animal identity. The resulting synthetic data are used to augment the real data available from the reference session to improve the training of recurrent neural network (RNN) decoders. We evaluate performance by comparing decoding performance to real recordings from the reference session. This approach combines latent space interpretability with a practical method for decoding when representational drift is present and labeled data are limited.

## 2 Methodology

### 2.1 Approach Overview

Two-photon calcium imaging data was recorded from mice performing a head-fixed auditory categorization task. We applied dPCA to project each session’s high-dimensional population activity onto a low-dimensional space of interpretable, task-specific latent axes. To overcome some limitations of the standard dPCA framework, including fixed trial lengths, batch inference, and sign-flip instability, we first engineered a specialized wrapper that enables single-trial transformation and, critically, single-trial inverse transformation back to neuron space. We then introduced a session augmentation strategy in which multiple sessions recorded from different sets of neurons are mapped into a shared latent space and then inverse-transformed through a single reference session’s decoder, producing synthetic trials expressed in a common neuron space. As shown in Fig. 1, the resulting augmented dataset, combining synthetic multi-session data with a small amount of real reference-session data, is used to train RNNs to decode trial type directly from neural activity, reducing the real-data requirement while maintaining generalization to held-out recordings.

**Fig 1.**
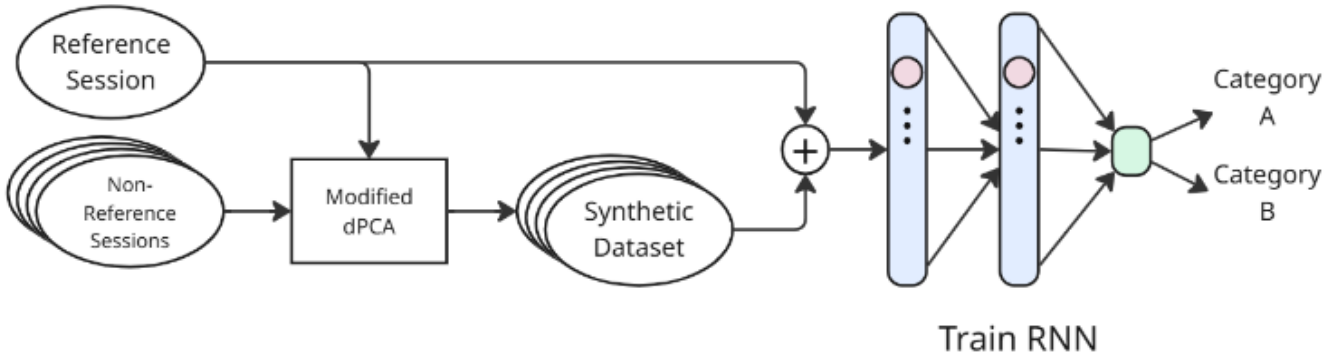
Overview of the proposed approach for the augmentation of a reference session using a dataset synthesized from non-reference sessions to improve decoding performance of an RNN.

### 2.2 Dataset

Seven mice were trained on a head-fixed auditory categorization task representing a modified “Cloud of Tones” paradigm (Fig. 2A) [16-19]. Neural activity in the Posterior Parietal Cortex (PPC) was recorded via two-photon calcium imaging of genetically encoded calcium indicators. The stimulus consisted of 5 sequentially presented tones drawn randomly from one of two non-overlapping frequency bands: low (5–10 kHz) or high (20–40 kHz), each composed of 10 predefined logarithmically spaced frequencies (Fig. 2B). The animal reported its category decision by licking either a left lickspout (low) or right lickspout (high), with a correct response yielding a 10 μL water reward. The lickspouts remained within reach throughout the entire trial. Prior to imaging, mice underwent multi-phase training: an initial phase teaching reward location via the lick-spouts, followed by approximately 14 sessions to acquire the auditory categorization rule, at which point expert animals consistently achieved high performance levels (e.g., 97% in example sessions).

**Fig 2.**
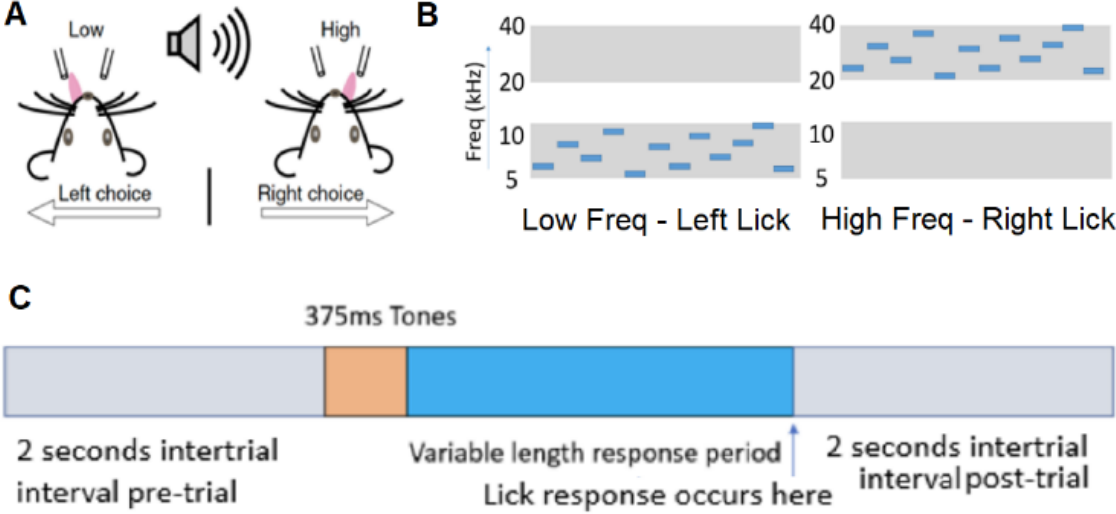
Cloud of tones experiment. (A) Illustration of overhead view of a mouse interacting with the behavior setup. (B) The mouse hears the auditory tones and licks to the side corresponding to the tone frequency category (low or high). (C) Each trial has a 2-second intertrial interval, followed by 375ms of Tones, followed by the animal response period, followed by a 2-second intertrial interval.

Each trial was structured with a 2-second intertrial interval (ITI), followed by 375 ms of tone playback, a variable response window during which the animal could lick at any time, and a final 2-second post-response ITI as shown in Fig. 2C. Because response timing varied across trials, neural data were aligned separately to two behavioral events: tone onset and first lick response. Neural activity was quantified as the trial-averaged discretized calcium event rate for each neuron, grouped by tone category (low vs. high frequency). A centroid calculation - weighting each frame’s activity by its time point, normalized by total activity - was used to rank neurons along the temporal axis of activity for visualization purposes.

### 2.3 Demixed Principal Component Analysis (dPCA)

Standard dimensionality reduction methods such as PCA project high-dimensional neural population activity onto axes of maximal variance, but these axes are not guaranteed to align with task-relevant variables and often yield biologically uninterpretable components [1]. Demixed principal component analysis (dPCA) addresses this limitation by decomposing population activity into components that each maximize variance attributable to a specific task variable [1] — here, Stimulus (cue category), Decision (choice), and a Condition Independent (CI) component reflecting shared temporal dynamics. Projecting neural trajectories onto these demixed axes reveals structure in population dynamics that single-neuron linear classifier analyses fail to capture consistently [1]. There are two changes made in the dPCA formulation relative to classical PCA. First, the compression and decompression steps do not reconstruct the neural activity directly, but the neural activity averaged over trials. Second, the decoding matrix *F* is optimized independently of the encoding matrix *D*, allowing greater flexibility in the forward and inverse transformations.

### 2.4 Inverse dPCA

To support cross-session reconstruction from longitudinal neural recordings, we developed an enhanced dPCA pipeline that addresses several limitations of the original algorithm (Fig. 3). The standard algorithm imposes rigid constraints: it requires all input trials to share an identical number of time samples, mandates batch-averaged inputs that preclude single-trial transformations, demands perfectly balanced trial counts across all experimental categories, and suffers from ambiguity where component directions may invert signs across training iterations. To address these limitations, we engineered a specialized wrapper around the original implementation that introduces high-fidelity preprocessing and structural shifts in the pipeline. To standardize temporal dimensions, we applied temporal linear interpolation to each trial, ensuring a consistent sample count between the initial tone onset and the mouse’s physical response. We further re-engineered the execution flow by decoupling training from inference; the model trains on the entire session’s data (cropped specifically to the task window) while inference is executed through a three-stage sequence of training, trial-by-trial transformation, and trial-by-trial inverse transformation. To overcome the batch inference requirement, the wrapper dynamically aggregates four supplementary trials of the same stimulus and decision labels to facilitate inference for a single target trial. Additionally, data imbalance is corrected during the training phase by populating underrepresented categories with “buffer trials” derived from the category average. Finally, to ensure longitudinal consistency in the latent space, we implemented a directions updater that monitors and corrects component sign-flips, ensuring that the orientation of the resulting components remains stable across the transform and inverse transform steps.

**Fig 3.**
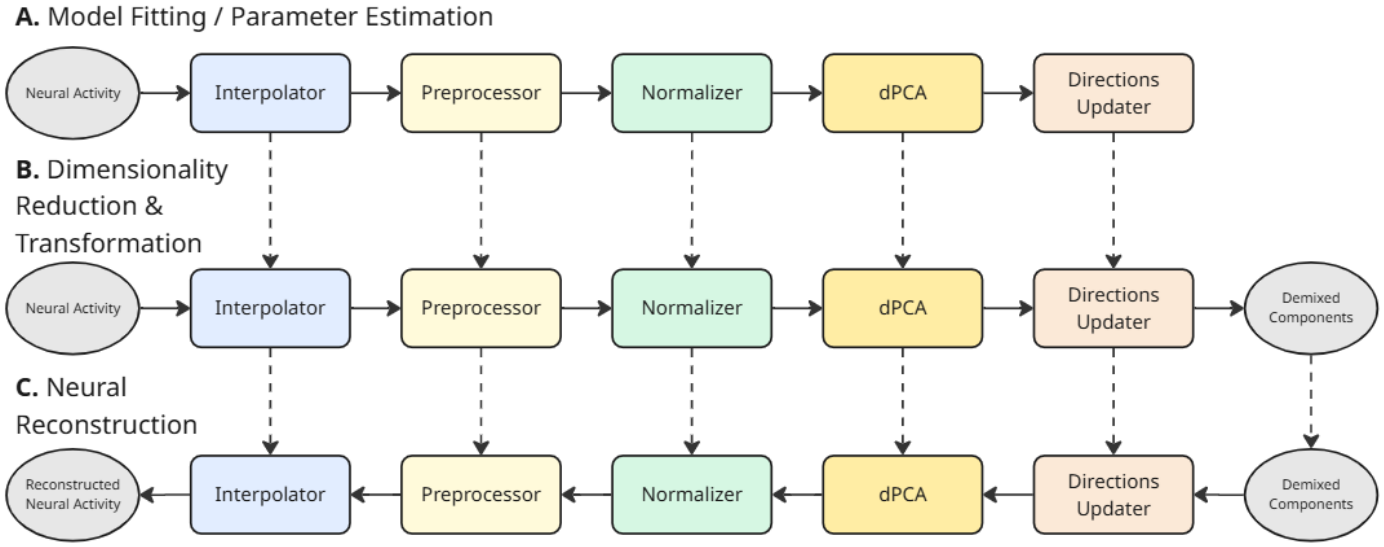
Detailed description of the dPCA modifications that aims to solve the base implementation’s limitations. We split the process into 3 separate pipelines: **A**. Model Fitting / Parameter Estimation, **B**. Dimensionality Reduction & Transformation, and **C**. Neural Reconstruction. The solid arrows represent the flow of data through each pipeline. The dashed arrows represent using the same learned parameters across the three pipelines.

We add a preprocessing step for interpolating trial data to have a similar number of timestamps while storing the interpolation parameters to be used in the other pipelines when needed. A postprocessing step is also added to fix the orientation of the learned dPCA component vectors to make the results more consistent and easier to compare different sessions if needed. Finally, we mitigated the batch-transform limitation of dPCA, enabling transformation of individual trials by splitting the learning phase from the transform phase. The learning phase uses all of the session data to find the encoder matrix *D* and decoder matrix *F* of the dPCA, while the transform phase uses these matrices to transform one single trial from neuron activity space to the experimental variable space

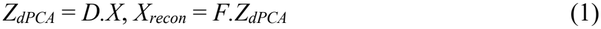

### 2.5 Session Augmentation

Once neural activity is reconstructed from the shared dPCA space, the common dimensionality of the dPCA representation enables activity recorded from one neuronal population to be reconstructed in the neuron space of another population, effectively translating neural activity across sessions as shown in Fig. 4. This assumes that the dPCA space represents latent variables similarly between sessions to be able to complete the transformation cleanly.

**Fig 4.**
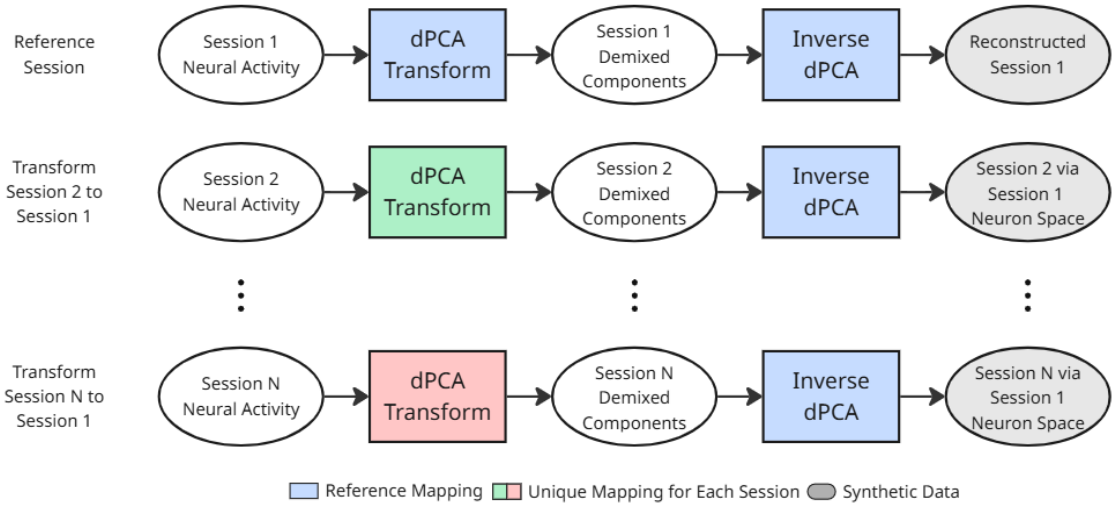
Modified dPCA for data augmentation. A different dPCA model is trained on each session and the transformation is done on all sessions. A single “reference” session’s dPCA model is then used to inverse transform all of the dPCA data from the experimental variable space to the neuron space of this specific reference session. This guarantees that all of the synthetic data is in the same neuron space even if their original sessions contained different neurons.

To evaluate the proposed cross-session transformation, we performed the experiment illustrated in Fig. 5. An RNN was trained primarily on the synthetic dataset generated by reconstructing recordings from multiple sessions into the neuron space of a reference session, thereby creating a substantially larger training set despite the original recordings containing different neuronal populations. A small subset of real trials from the reference session was also included during training to preserve session-specific characteristics and facilitate adaptation to the target neuronal population. Validation and testing were performed exclusively on held-out real trials from the reference session to ensure that performance was assessed on authentic neural recordings without introducing distributional differences between training and evaluation data. This experimental design reflects a practical scenario in which an experimenter wishes to deploy a neural decoder for a newly recorded neuronal population while minimizing the amount of new training data required. By using previously collected recordings from other sessions and translating them into the reference neuron space, the proposed framework enables rapid training of an accurate decoder without the need to acquire large amounts of additional labeled data.

**Fig 5.**
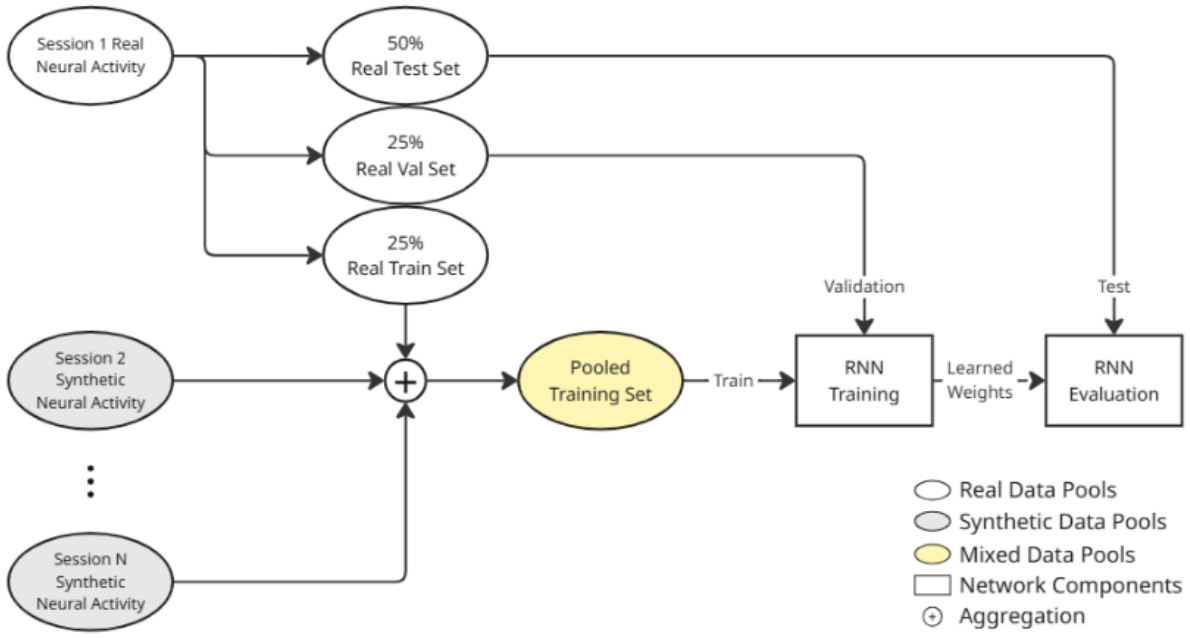
Training an RNN on real and synthetic data. The reference session is split into training, validation and test sets where the test set is the largest. The training subset of the real data is combined with all of the synthetic data trials into one combined training set which is used to train the RNN. The validation and test sets are purely real data. The RNNs are trained to predict the experiment type – stimulus and decision types – from the neuron activity directly.

The RNN architecture used comprises a single layer long short-term memory (LSTM) with 32 neurons and a tanh activation function and a sigmoid recurrent activation function initialized using a Glorot uniform distribution [20]. This layer is followed by a single-neuron fully connected layer connected to the last sequence of the LSTM with a sigmoid activation function. The RNN is trained with binary cross-entropy loss.

### 2.6 Evaluation Metrics

Model performance is assessed across three fixed data partitions of the reference session (10% training, 10% validation, and 80% test) using two metrics: classification accuracy and area under the receiver operating characteristic curve (AUC-ROC). The accuracy measures the proportion of correctly classified trials at a 0.5 decision threshold. AUC-ROC provides a threshold-independent measure of discriminability between the two classes, with a value of 0.5 indicating chance-level performance and 1.0 indicating perfect separation. Both metrics are evaluated independently for the Stimulus (low vs. high frequency) and Decision (left vs. right lick) classification targets.

## 3 Results

### 3.1 Neuron Calcium Traces

We first examined the neural population activity recorded during the auditory categorization task to characterize task-related representations in PPC. Population analysis revealed a significant proportion of category-selective neurons. In tones-aligned rasters, neurons showed elevated activity preferentially during the tones epoch, with high-frequency trials eliciting overall higher activity than low-frequency trials during this window as shown in Fig. 6. In response-aligned rasters, the pattern is reversed, with high-frequency trials showing larger activity profiles around the lick response. This differential encoding across trial categories and behavioral epochs demonstrates that PPC encodes both sensory category and motor response information during the auditory categorization task.

**Fig 6.**
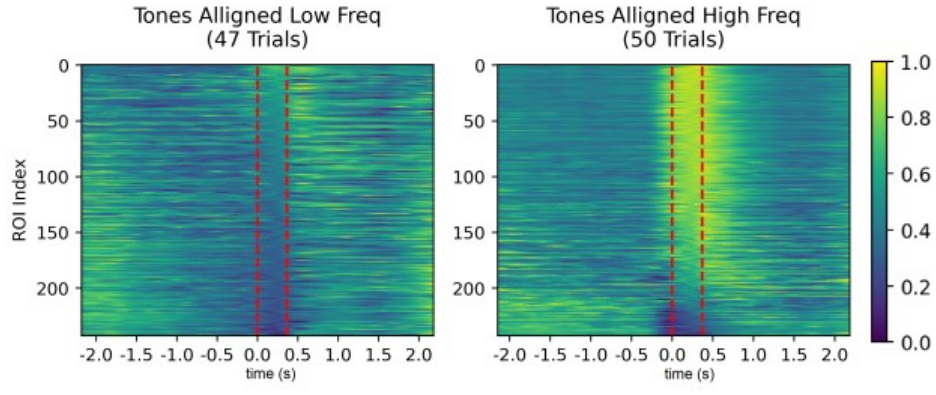
Tones-aligned rasters of a sample neuron. All trials are aligned to the tones period (red dashed lines) while the mouse response is not fixed due to the variable-length response period.

### 3.2 Trial-by-Trial dPCA Transformation

When performing dPCA analysis on all sessions, we were able to deduce the variance percentages for each session recorded. Fig. 7A shows the dPCA variance distribution of a sample session showing that stimulus is the most dominant component represented by the session. Fig. 7B shows how each dPCA variable changes within the trial from the start of tones till the mouse response. The figure demonstrates that the Stimulus component can separate high versus low frequency trials, while the Decision Component can separate left versus right lick directions. The SD-Interaction Component combines the two variables into one component that can be interpreted as separating the “correct” trials (High Freq Right Lick, Low Freq Left Lick) from the “incorrect” trials (High Freq Left Lick, Low Freq Right Lick). Finally, the Condition Independent Component is consistently increasing which shows that it can represent the flow of time.

**Fig 7.**
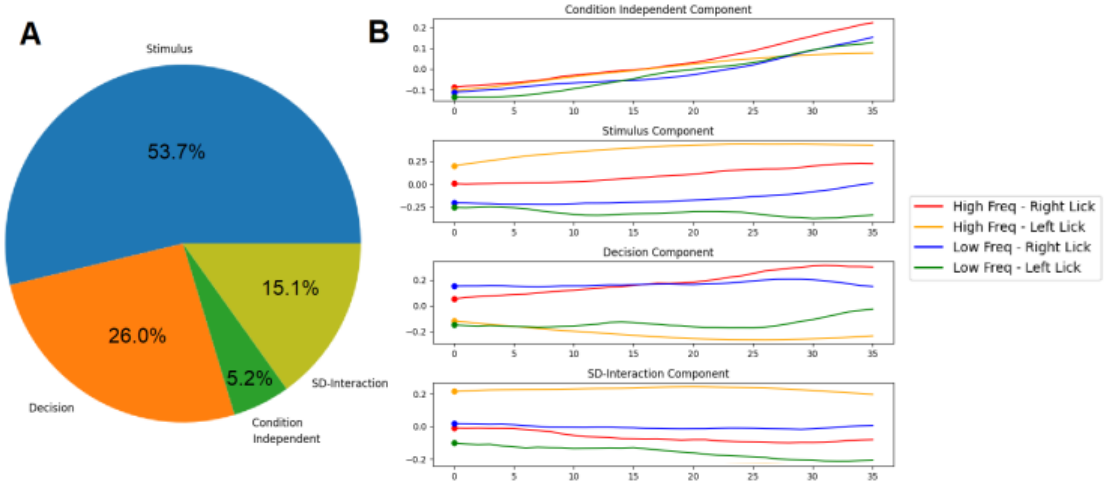
Representations of the dPCA outputs for a particular session. (A) dPCA variables’ variance percentages. (B) dPCA variable space representation for each trial type. Each line shows the change of a sample trial for each trial type for each of the four dPCA variables. A circle represents the start of tones time and the line finishes at the mouse response time.

### 3.3 dPCA Reconstruction

We next evaluated whether the proposed cross-session reconstruction framework could generate realistic synthetic neural recordings in the neuron space of a reference session. Fig. 8 illustrates synthetic neural activity generated by reconstructing data from one session into the neuron space of a reference session. The proposed framework successfully translated neural activity from a sample session into the neuron space of a designated reference session, producing synthetic recordings that preserve the neuronal population characteristics of the reference session while retaining the task-related dynamics of the source session. The figure demonstrates that the synthetic data behaves similarly to the reference session, where the neurons are mostly inactive before the start of tones and then become more active around the end of the tones period.

**Fig 8.**
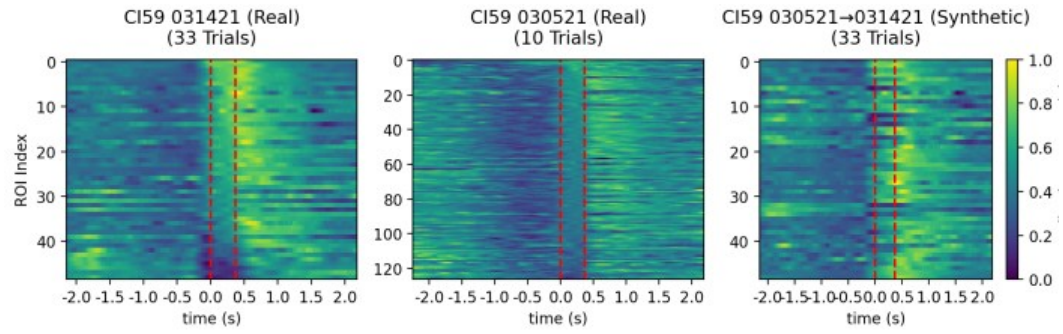
Sample generated synthetic data. The left subplot shows the real data recorded in the reference session. The center subplot shows the real data recorded in another sample session. The right subplot shows the synthetic data generated from the sample session after translating it to the reference session’s neuron population.

Directly quantifying the fidelity of these reconstructed recordings is inherently challenging because there is no ground-truth correspondence between neurons recorded in different sessions. Consequently, conventional metrics, such as neuron-by-neuron reconstruction error or correlation, cannot be computed. Instead, the quality of the synthetic data is best assessed through its functional utility. If the reconstructed recordings successfully preserve behaviorally relevant information while expressing it in the reference neuron space, they should serve as effective training data for a neural decoder. We therefore evaluate the proposed reconstruction indirectly by training a decoder on the augmented dataset and measuring its ability to generalize to held-out real recordings from the reference session.

### 3.4 dPCA Session Augmentation

To determine whether the proposed cross-session augmentation improves neural decoding, we evaluated RNN performance as progressively more recording sessions were incorporated into the augmented training dataset. Fig. 9 summarizes the results aggregated across all animals. The augmentation sweep evaluates each metric as a function of the number of synthetic sessions added to training, ranging from zero (real reference trials only) to the total number of reconstructed sessions available for that animal. For each value of *i*, a fresh model is trained and evaluated, so each point on the curve reflects an independently fitted model. The validation partition is used exclusively for early stopping during training and is never used to select hyperparameters post-hoc; the test partition is held out entirely until final evaluation.

**Fig 9.**
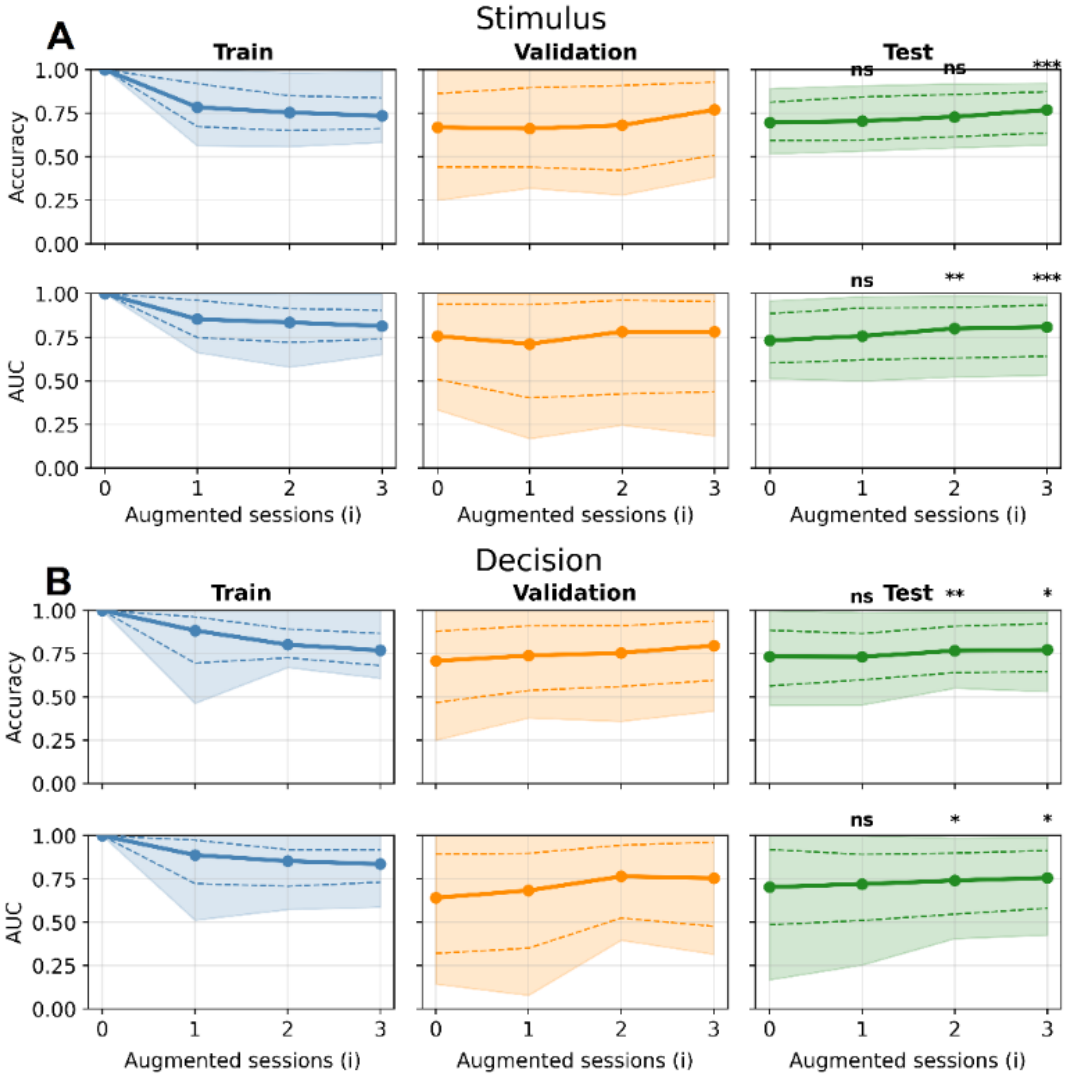
Aggregated results for decoding (A) the Stimulus (High vs Low Freq) and (B) Decision (Left vs Right Lick) for all animals. For each value of (*i* > 0), we check the significance of the performance improvement in the Accuracy and AUC metrics between this value of *i* and *i* = 0 for the test set. \**p* < 0.05, \*\**p* < 0.01, \*\*\**p* < 1e-3, Wilcoxon signed-rank test.

Across all evaluation metrics, validation and test performance consistently and gradually improved as the number of sessions contributing synthetic training data increased. A mean accuracy and AUC of 0.77 and 0.81, respectively, was obtained when synthetic data from three sessions was used to decode the stimulus variable compared to a mean accuracy and AUC of 0.69 and 0.73, respectively, when using the reference session data only. Similar enhancement was obtained when decoding the decision variable (Accuracy and AUC of 0.78 and 0.76, respectively, when using synthetic data from three sessions versus an accuracy and AUC of 0.72 and 0.69, respectively, when using the reference session data only). These statistically significant improvements (Stimulus: *p* < 1e-3, Decision: *p* < 0.05, Wilcoxon signed-rank test) indicate that incorporating reconstructed data from additional sessions enhances the decoder’s ability to generalize to previously unseen real recordings.

In contrast, training performance exhibited a slight decrease as the augmented dataset grew in size (Stimulus: Accuracy and AUC of 0.74 and 0.82, respectively, when using synthetic data from three sessions versus an accuracy and AUC of 1.00 and 1.00, respectively, when using the reference session data only; Decision: Accuracy and AUC of 0.77 and 0.84, respectively, when using synthetic data from three sessions versus an accuracy and AUC of 1.00 and 1.00, respectively, when using the reference session data only). This behavior is expected, as the increasingly diverse training set presents a more challenging learning problem for the relatively simple RNN architecture employed in this study. Rather than indicating overfitting or reduced data quality, the lower training performance suggests that the model capacity becomes the limiting factor as additional synthetic data are introduced.

Because the validation and test sets remained identical across all experiments, the observed improvements on these datasets can be attributed directly to the larger and more diverse augmented training set. These findings suggest that the proposed reconstruction framework effectively uses cross-session recordings to improve decoder generalization and further imply that more expressive neural network architectures may achieve even greater gains when trained on the expanded dataset.

## 4 Conclusion

We have presented an approach for augmenting neural population recordings using latent space analysis and demonstrated its utility for training RNN decoders on calcium imaging data collected across multiple sessions. Our dPCA analysis confirmed that population-level activity in PPC is robustly organized along task-relevant axes corresponding to stimulus and decision categories. Critical modifications to the standard dPCA framework made it possible to reliably reconstruct neural activity from the latent space. Using this reconstruction, we showed that synthetic trials generated from non-reference sessions and translated into a shared neuron space provide a meaningful training signal: as the number of augmented sessions increases, RNN decoding performance on held-out real data improves consistently across all evaluation metrics for both the Stimulus and Decision categories. Future work should assess the robustness of the approach to representational drift across longer timescales, explore whether the assumption that the latent space captures equivalent factors across sessions holds under task variations, and investigate whether learned decoder weights trained on augmented data generalize across animals. The proposed approach is particularly relevant to settings where a neural decoder is deployed on a small subset of newly recorded data from a specific population of neurons but has access to prior recordings from different neuronal ensembles – a setting relevant to BCI applications that increases patient independence when a caregiver is unavailable.

## Acknowledgments

This work was supported in part by NIH Award #UH3NS109845 to K. Oweiss.

